# xfastp: up to 7-fold faster than fastp

**DOI:** 10.64898/2026.12.20.775684

**Authors:** Qigang Li, Yuan-Ming Zhang

## Abstract

FASTQ quality control and adapter trimming are performed on essentially every sequencing dataset; fastp is the most widely used tool for this step and is highly optimized, especially for speed. We asked how much of its remaining computational cost is intrinsic to the task and how much represents overhead in the data path. We present xfastp, a reimplementation of fastp that follows fastp’s options, filters, and algorithms, produces the same statistics and reports, and reorganizes both the processing pipeline and the per-read operators. For 100 million human read pairs (151 bp paired-end), xfastp is 3.8-fold faster than fastp 1.4.0 on plain gzip input and 7.1-fold faster on BGZF input, with identical FASTQ output across all 45 tested option combinations; with a single processing thread, total CPU per 20 million read pairs decreases from 244 s to 51 s. By demonstrating how these gains were achieved in an already optimized and widely used tool, this study may inform the optimization of other bioinformatics software.

**Highlights:**

- xfastp accepts fastp’s options and writes the same statistics, filters and reports.
- For 100 million human read pairs it is 3.8- to 7.1-fold faster than fastp 1.4.0.
- The speedup comes from optimizing the pipeline, the per-read operators and their implementation.

## Introduction

High-throughput sequencing has been in use for nearly two decades, and FASTQ has become the standard format for its reads. Before alignment or assembly, these reads pass through quality control and adapter trimming, and the quality of that step propagates into the results that follow [1]. Many tools address this step: Cutadapt [2] and Trimmomatic [3] are widely used for adapter trimming and quality pruning, the FQC Dashboard [4] and the NGS QC Toolkit [5] report data quality, and fastp [6] performs the whole task in a single pass and has become the most widely used tool. fastp has also been heavily optimized, particularly for speed [7] [8], which makes it a demanding baseline.

Against this demanding baseline, we asked whether the same task could be carried out faster without changing its results, and we developed xfastp to test this question. xfastp retains fastp’s options, filters and algorithms and reproduces its output files and reports, but reorganizes how records flow through the tool. We measure where the time is spent, separate the cost required by the task from the overhead it does not require and compare the output with fastp’s option by option. The sections below present the design, the measurements, and the comparison.

## Methods

### Design

xfastp neither links against nor incorporates fastp code; its option syntax, filter order and algorithms follow those of fastp so that the outputs remain comparable. xfastp organizes preprocessing into four stages connected by a bounded ring of batches (Figure S1). Two persistent threads, one per input file, inflate the input into 64 MB chunks using a rapidgzip-derived reader [9] with an ISA-L DEFLATE backend, and each chunk is written as an independent gzip member. A boundary scan of each chunk produces one descriptor per record containing the offsets of its fields, so no record is materialized as an object and parsing reduces to pointer arithmetic. The ring holds (workers + 4) batches, decoupling decompression from the worker pool. Workers run quality statistics, duplication analysis, trimming, overlap analysis, filtering and output construction; each worker compresses the batch it has just produced, so compression overlaps the next decompression. A single writer flushes batches in input order, so output order is deterministic. Defaults are 4 workers, one decompress thread per input file, and 64 MB chunks.

### Implementation

Records are processed in place: trimming advances a pointer and adjusts a length, so a trimmed read remains a view into the batch buffer, and an untouched read is written out as its raw bytes. Post-filter statistics are computed from the pre-filter snapshot, so a read that passes unchanged costs no second pass. Duplication analysis hashes a read pair using AVX2 over a transposed prime table and performs test-and-set operations on 64-bit words in a 1 GB Bloom bitmap. All per-read state — statistics, filter and adapter tallies, the insert-size histogram and the duplication counters — is private to each worker, so the per-read path requires no lock and shares no cache line with other workers; the only shared write is the bitmap test-and-set operation. Table S1 lists the optimizations that make up xfastp, with the cost each one avoids and where it is implemented; the main text describes only the pipeline, the in-place record handling, the post-filter statistics and the per-worker state.

### Benchmark setup

All benchmarks used a 100 million read-pair subset of the HG002 NovaSeq 6000 PCR-free 35× dataset (151 bp paired-end), downloaded from the UCSC Genomics Institute (https://cgl.gi.ucsc.edu/data/giraffe/mapping/reads/real/HG002/). The first 100 million read pairs were taken from the R1 and R2 files and written in two formats: plain gzip generated with pigz -6 (a single gzip member) and BGZF generated with bgzip -6 [10] (independent 64 kB blocks). We compared fastp 1.4.0 [8] with xfastp on a server with two 96-core AMD EPYC 9654 processors and 2.2 TB of memory; the input files were stored on four 3.5 TB NVMe SSDs in one logical volume. Uncompressed output is written to /dev/null and /dev/zero, and gzip-compressed output to /dev/shm. Phase-level measurements used a 20 million read-pair plain gzip subset with one processing thread. fastp was built with the same per-phase RDTSC timers as xfastp –profile. xfastp accumulates the ticks per thread, whereas the instrumented fastp build uses shared atomic counters; therefore, per-phase values are reported only for one processing thread, where the timers do not contend, and pipeline costs were obtained from uninstrumented threads. fastp 1.4.0 was built from commit ee125a5 of the fastp repository and xfastp from commit d38360b.

### Compatibility testing

xfastp accepts fastp’s options and produces the same reports. We verified this by running fastp 1.4.0 and xfastp with identical options on the same 2 million read-pair subset using one processing thread and comparing every output file and the JSON report (Table S2). The outputs agreed across all 45 option paths. Because duplication analysis is non-deterministic under multiple threads in both tools, the equivalence test used a single processing thread.

## Results and discussion

### End-to-end throughput

Figure 1a-d (Table S3) shows a 2×2 design: plain gzip (a single member) or BGZF (independent 64-kB blocks) on input, and uncompressed or gzip output. Uncompressed output is the mode a pipeline can consume directly through a pipe (mkfifo); gzip output adds compression to the measured path. Plain gzip is a single stream, so it offers no independent blocks to inflate in parallel: a second decompression thread per file does not improve xfastp’s runtime (42.1 s at d=1 against 47.1 s at d=2). On plain gzip, xfastp is 3.7–3.8-fold faster than fastp: 42.1 s against 160.0 s, and 43.5 s against 159.3 s with gzip output. On BGZF, using d = 2 is advantageous: xfastp’s best time falls from 46.9 s to 30.7 s and its speedup over fastp increases to 7.1-fold (30.7 s against 217.3 s; 32.8 s against 232.2 s with gzip output; Figure 1c,d). Compressing inside the workers makes gzip output add little overhead for xfastp on plain gzip (42.1 s to 43.5 s) and reaching the plateau requires two additional processing threads (8 instead of 6).

**Figure 1.**
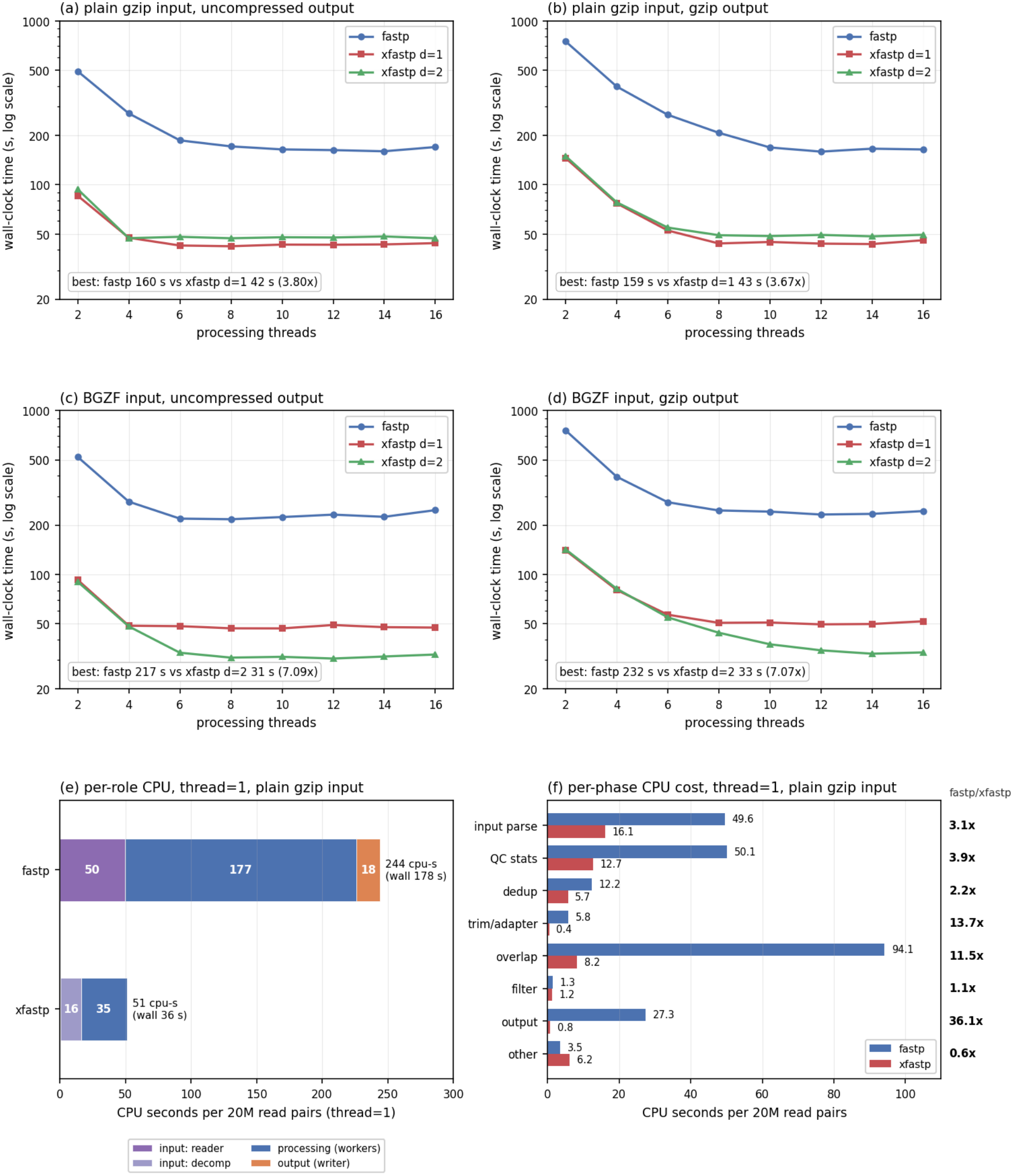
xfastp versus fastp 1.4.0 on 100 million human read pairs. (a) Plain gzip input, uncompressed output: wall-clock time against processing threads. (b) Plain gzip input, gzip output. (c) BGZF input, uncompressed output. (d) BGZF input, gzip output. In (a)-(d), d=1 and d=2 denote one and two decompression threads per input file. (e) Per-role CPU at one processing thread on a 20 million read-pair plain gzip subset: input (reading and decompression; reader or decompress threads), processing (workers), and output (writer threads). (f) Per-phase CPU on the same subset and setting; the right-hand column gives the fastp 1.4.0/xfastp ratio.

### Distribution of CPU time

At one processing thread, fastp spends 244 CPU-seconds per 20 million read pairs and xfastp 51 CPU-seconds (Figure 1e). The input (reading and decompression) costs 49.6 CPU-seconds in fastp’s two reader threads versus 16.1 in xfastp’s decompression threads and reader, processing (worker threads) cost 176.7 versus 35.1 CPU-seconds; and the output (writer) cost 17.8 versus less than 0.1 CPU-seconds. The corresponding wall-clock times were 177.6 s and 36.3 s, respectively, indicating that with one processing thread both tools are limited primarily by their processing stages.

### Per-phase cost

Splitting worker time by phase reveals the source of the 5.0-fold difference in processing cost (Figure 1f; Table S4). Overlap analysis is the largest component in fastp and accounts for the largest absolute saving in xfastp, decreasing from 94.1 to 8.2 CPU-seconds. Both tools scan the same offsets with a bounded 32-base compare and identify the same overlaps, and the difference is that xfastp inlines the comparison into the scan, whereas fastp calls its SIMD kernel once per offset. Output construction is the next largest component, costing 27.3 CPU-seconds in fastp versus 0.8 CPU-seconds in xfastp: an untouched read is written out as its raw bytes, leaving the writer thread with almost nothing to do. Quality statistics cost 50.1 versus 12.7 CPU-seconds, and duplication analysis costs 12.2 against 5.7 CPU-seconds. Filtering, a short per-read predicate in both tools, is essentially unchanged.

### What determines the plateau

Both tools reach a plateau as processing threads are added: xfastp after 6 processing threads and fastp after 8 (Figure 1a,b). This plateau is not imposed by the worker pool but by input processing (reading and decompression). The CPU cost of the uninstrumented threads (fastp’s reader threads, xfastp’s decompress threads and reader) — measured at 8 processing threads on the 20 million subset and scaled to 100 million read pairs — predicts the observed plateau values (158.5 s and 40.5 s). Beyond this point, the remaining wall-clock time is attributable to input processing rather than worker processing.

### Parallel decompression is effective in xfastp

BGZF stores the data in independent 64-kB blocks, which can be inflated in parallel; consequently, two decompression threads per input file improve xfastp performance (Figure 1c; Figure S2a). fastp’s BGZF runs do not show this benefit: at the same thread counts, they are slower than its plain gzip runs, and the 16-thread run is slower than the 8-thread one (Figure 1c; Figure S2b,c). Thus, the format alone does not decide the outcome: a small, fixed decompression pool allows the independent blocks to be exploited effectively, whereas a pool that scales with the visible CPU cores incurs costs that outweigh its benefits.

### Taken together

Two factors account for the faster performance of xfastp. First, xfastp consumes less CPU per read, thereby reducing the number of processing threads required. Second, because the throughput plateau is determined by input processing, xfastp lowers this plateau by reading and decompressing in parallel wherever the input format permits.

This comparison is not intended to imply that fastp is slow: it has been optimized for speed over many years and releases and is among the fastest general-purpose preprocessing tools available. Nevertheless, even a tool at this level of optimization still leaves room for improvement in its design and implementation, and exploiting that room yielded a several-fold gain. Newer tools, or those that have not undergone years of tuning, are likely to offer greater opportunities for improvement. Identifying such opportunities is also less costly now: with AI-assisted analysis, a data path can be examined end to end, and candidate modifications can be written, benchmarked, and verified in rapid succession. Given the potential for multi-fold speedups in a step performed on essentially every sequencing dataset, such effort is well justified.

## Conclusion

By combining optimizations across the pipeline, record representation, per-read operators and concurrency (S1), xfastp retains fastp’s options, filters, algorithms and reports while achieving several-fold speedups. These changes may offer actionable guidance for accelerating other bioinformatics software.

## Author contributions

Yuan-Ming Zhang: funding acquisition; writing—review and editing; supervision; project administration. Qigang Li: Conceptualization; investigation; writing—original draft; formal analysis; validation; methodology; software.

## Acknowledgments

This study was supported by the National Natural Science Foundation of China (32470657).

## Data availability statement

xfastp is available at https://github.com/liqg/xfastp under the MIT license, including its build scripts and the rapidgzip submodule. Supplementary figures are in the Supplementary Information. The benchmark reads are hosted by the UCSC Genomics Institute (https://cgl.gi.ucsc.edu/data/giraffe/mapping/reads/real/HG002/); the 100 million read-pair subset and its plain-gzip and BGZF encodings were derived from them.

