## Supplementary_Information for "xfastp: up to 7-fold faster than fastp"

### Supplementary Figures

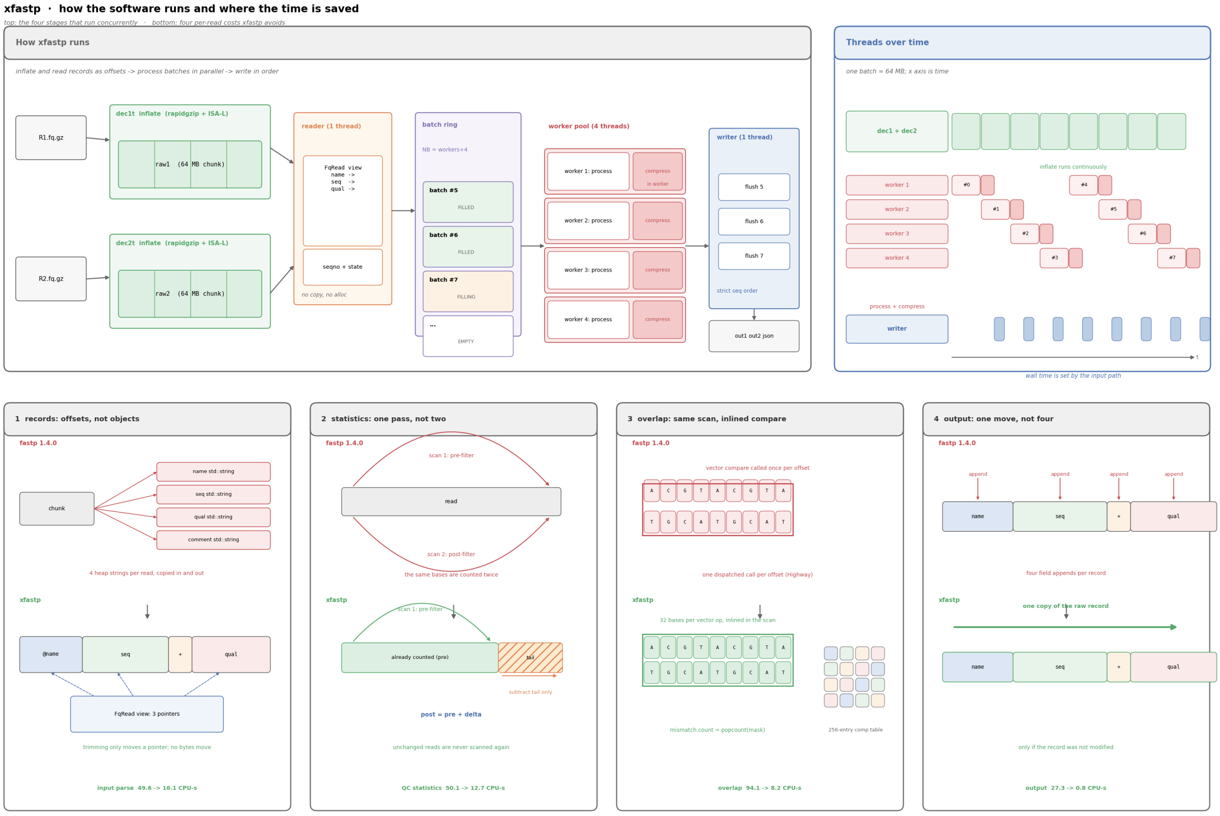



**Figure S1. xfastp software design and the four per-read optimizations.** (Top left) Data path as the software runs. Two persistent decompression threads (dec1t, dec2t) inflate the two input files with rapidgzip and ISA-L into 64 MB chunks (raw1, raw2). A single reader thread builds FqRead views by pointer arithmetic, without copying or allocating, and fills a ring of workers + 4 batch slots, tagging each batch with a sequence number. Four worker threads run the filters and statistics on a batch and compress its output inside the worker (ISA-L level 1, one independent gzip member per batch). A single writer flushes batches in sequence order. (Top right) Threads over time, one batch (64 MB) per step: decompression runs continuously, workers overlap processing and compression with the next inflate, and the writer follows in sequence; wall-clock time is set by the input (reading and decompression). (Bottom) The four per-read costs xfastp avoids, with CPU costs per 20 million read pairs at one processing thread (Table S4). (1) Records are described by offsets into the decompressed chunk and trimmed by advancing pointers, instead of being materialized as an object with four heap strings (input parse 49.6 to 16.1 CPU-s). (2) Post-filtering statistics are derived from the pre-filtering pass (post = pre + delta), so unchanged reads are not scanned a second time (QC statistics 50.1 to 12.7 CPU-s). (3) Both tools scan the same offsets with a bounded 32-base compare and find the same overlaps; xfastp inlines the compare into the scan, while fastp calls its SIMD kernel once per offset through a dispatched function (overlap 94.1 to 8.2 CPU-s). (4) An unmodified record is written with a single copy of its raw bytes instead of four field appends (output 27.3 to 0.8 CPU-s).

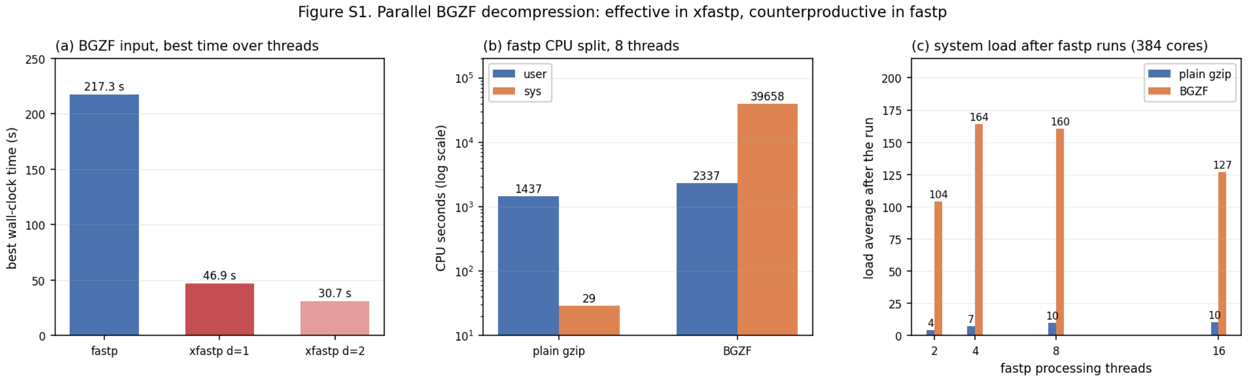


**Figure S2. Parallel BGZF decompression is effective in xfastp and counterproductive in fastp 1.4.0.** (a) Best wall-clock time on BGZF input over all thread counts, for fastp 1.4.0 and for xfastp with one and two decompression threads per input file. (b) fastp 1.4.0 CPU time in user and kernel space at 8 processing threads, on plain gzip and on BGZF input (log scale). (c) System load average immediately after each fastp 1.4.0 run, on the 384-logical-CPU server.

#### Supplementary Tables

All tables are provided in the supplementary spreadsheet sup_tables.xlsx, one sheet per table.

**Table S1. The optimizations that make up xfastp.** Every optimization implemented in `src/xfastp.cpp`, grouped by layer (pipeline, record representation, per-read operators, concurrency), with the cost each one avoids and its location in the source. The main text describes only four of them.

**Table S2. Output and report equivalence with fastp 1.4.0 across option paths.** Each row is one run of fastp 1.4.0 and one run of xfastp on the same 2 million read-pair subset with one processing thread; every output file and the JSON report are compared. All 45 option paths agree.

**Table S3. End-to-end wall-clock time on 100 million read pairs.** Best time over the thread matrix (2 to 16 processing threads) for each tool on plain gzip and BGZF input, with uncompressed and gzip output; d=1 and d=2 denote one and two decompression threads per input file.

**Table S4. Per-phase CPU cost at one processing thread.** Per-phase CPU cost on the 20 million read-pair plain gzip subset at one processing thread, measured with the same per-phase rdtsc timers in both tools.

#### Benchmark dataset

The 100 million read-pair benchmark set was derived from the HG002 NovaSeq 6000 PCR-free 35x FASTQ files hosted by the UCSC Genomics Institute (https://cgl.gi.ucsc.edu/data/giraffe/mapping/reads/real/HG002/; R1 29,911,262,422 bytes, R2 31,043,207,981 bytes). The first 400,000,000 lines of each file (= 100 million read pairs) were taken and written in two formats: plain gzip (`pigz -6`, a single member) and BGZF (`bgzip -6`, 64 kB blocks). The four tables are in sup_tables.xlsx.
